# Diverse pathoadaptive trajectories enable *Pseudomonas aeruginosa* to coexist with *Staphylococcus aureus*

**DOI:** 10.64898/2026.12.01.770581

**Authors:** Laura Camus, Sylvère Bastien, Cédric Badiou, François Vandenesch, Anne Doléans-Jordheim, Erwan Gueguen, Karen Moreau

## Abstract

The genetic adaptation of *Pseudomonas aeruginosa* within the lungs of Cystic Fibrosis (CF) patients affects its interactions with co-infecting *Staphylococcus aureus*. Acute infection strains of *P. aeruginosa* typically outcompete *S. aureus*, whereas chronic infection strains often coexist with it. Whether this transition follows a conserved genetic pathway or arises from multiple evolutionary routes remains unclear. To address this question, we combined *in vitro* experimental evolution, Transposon-sequencing and comparative genomics of clinical isolates. *In vitro* evolution showed that *P. aeruginosa* spontaneously shifted to coexistence in 55% of independent lineages, primarily through convergent mutations in the quorum-sensing regulator *lasR*. This transition occurred at similar frequencies in monoculture and co-culture with *S. aureus*, suggesting that the initial loss of antagonism is an intrinsic consequence of pathoadaptive evolution. Comparative genomics of twelve competitive-coexistent clinical pairs revealed highly heterogeneous mutational profiles across patients, and genome-wide association analyses failed to identify a universal genetic signature discriminating the two phenotypes. Nevertheless, recurrent mutations in quorum sensing, alginate biosynthesis, efflux pumps, and transcriptional regulators pointed to functional convergence at the pathway level. In parallel, Tn-seq experiment identified metabolic constraints specific to the maintenance of coexistence: amino-acid biosynthesis and thiamine metabolism were required for *P. aeruginosa* fitness in co-culture, whereas glucose catabolism was deleterious. Crucially, these maintenance genes did not overlap with those driving the establishment of coexistence, demonstrating that the loss of virulence and subsequent ecological persistence are genetically distinct processes. Our results support a model in which coexistence arises from diverse genetic trajectories converging on attenuated virulence and metabolic rewiring.

## INTRODUCTION

*Pseudomonas aeruginosa* can colonize various ecosystems owing to its large, versatile genome. These features are particularly important in Cystic Fibrosis (CF) pulmonary infections during which the bacterium has to cope with antibiotic, oxidative, nutritive and immune response stresses [1, 2]. Despite this hostile environment, *P. aeruginosa* can persist for years within the airways, leading to chronic and hard-to-treat infections. The adaptation of *P. aeruginosa* to the CF lung is driven by a rapid accumulation of mutations during the initial years of colonization [1, 3–7], including single nucleotide polymorphisms (SNPs), small insertions and deletions (indels), and larger deletion or recombination events [8–11]. Longitudinal genomic studies have documented a wide variety of mutations in CF-adapted isolates, reflecting the intense diversification promoted by the heterogeneous pulmonary environment [3–7, 10–13]. This heterogeneity fosters the emergence of numerous *P. aeruginosa* sub-populations specialized for distinct ecological niches [2, 6, 7, 14].

Despite this diversification, several genes and intergenic regions of *P. aeruginosa* are recurrently mutated and considered pathoadaptive: the genes encoding antibiotic targets and efflux pumps (*gyrAB*, *mex* genes), regulators of biofilm formation (*algU*, *mucA*) and resources acquisition (*cbrAB*), as well as major virulence factors (*pvdS*, *lasR*, *rpoN*, *exsA*) [2, 7]. As a result, these genetic adaptations drive *P. aeruginosa* towards high-persistence phenotypes such as increased antibiotic resistance and biofilm formation, slowed metabolism and decreased virulence compared to reference and non-adapted strains [2, 15]. Besides improving its resistance to antimicrobials and the host immune system, this adaptation appears to affect its intra- and interspecies microbial interactions. Indeed, the low-virulence state of *P. aeruginosa* is related to a rewiring of its quorum sensing (QS) systems and a decreased secretion of antimicrobial factors such as the protease LasA, phenazines and *2-heptyl-4-quinolinol 1-oxide (*HQNO) molecules [16–18]. This attenuated virulence has direct consequences for the interaction of *P. aeruginosa* with *Staphylococcus aureus*, the other major pathogen in CF airways. While reference and acute-infection strains of *P. aeruginosa* strongly inhibit *S. aureus* growth [19, 20], CF-adapted *P. aeruginosa* isolates with reduced antagonistic behavior fail to suppress *S. aureus*, leading instead to a stable coexistence between the two species [20–27]. Such coexisting interaction was even shown to promote the survival of both pathogens by increasing their antibiotic resistance and allowing trophic cooperation [22, 24, 27]. In this context, the coexistence state between *P. aeruginosa* and *S. aureus* could favor their persistence in the lungs and help explain the high prevalence of co-infections in CF patients, estimated at 20 to 50% depending on patient cohorts [25, 28].

Although the coexistence with *S. aureus* appears to result from the decreased virulence of *P. aeruginosa* driven by its adaptation to the CF lung environment, it remains unknown whether this phenotypic shift follows a conserved genetic pathway or emerges from multiple, patient-specific evolutionary trajectories. Furthermore, the genetic determinants involved in the initial establishment of coexistence may differ from those required for its subsequent maintenance. To address these questions, we combined *in vitro* experimental evolution, Transposon-sequencing (Tn-seq) and comparative genomics of paired clinical isolates from co-colonized CF patients.

## MATERIAL AND METHODS

### Bacterial strains and competition tests

The bacterial strains used in this study and their morphological features (mucoidy, pigmentation, metallic sheen) are listed in Table S1. A total of 12 *S. aureus* and 24 *P. aeruginosa* CF clinical strains were isolated from the sputa of twelve patients monitored in the two CF centers of Lyon (Hospices Civils de Lyon (HCL)). One patient provided the strain used for Tn-seq, the eleven others provided the paired isolates used for comparative genomics. These patients were co-colonized by one to three isolates of *P. aeruginosa* and one isolate of *S. aureus* for periods ranging from 20 to 66 months.

The interaction state was determined for each *S. aureus*-*P. aeruginosa* pair by growth inhibition tests on Tryptic Soy Agar (TSA) as previously described [24, 27]. The presence and size of an inhibition halo were assessed around the *P. aeruginosa* drop to determine the type and strength of the interaction state (Fig. S1). For competition tests on filters, overnight cultures were diluted to an OD_600nm_ = 0.05. 100µL of the bacterial inoculum were mixed with 100µL of LB for monocultures. For co-cultures, 100µL of the *S. aureus* suspension was combined with 100µL of the *P. aeruginosa* suspension. Then, 10µL of each prepared suspension was dropped on a filter (Millipore® HAWPO2500) placed on a TSA plate and incubated for 24h at 37°C. After incubation, the filter was transferred to a 15 mL Falcon tube containing 1.5mL of PBS, vortexed, serially diluted and plated on mannitol salt agar and cetrimide agar to isolate *S. aureus* and *P. aeruginosa*, respectively. After incubation overnight at 37°C, bacterial concentrations of both species were determined. The type and strength of the interaction state was quantified using a competition index, calculated by dividing the *S. aureus* concentration in monoculture by that in co-culture (Fig. S1).

### Bacterial mutant construction

All plasmids and primers used in this study are detailed in Table S2. The knockout Δ*yecS-fliY* and Δ*algG* mutants were generated in the *P. aeruginosa* PA190A strain *via* allelic exchange using the suicide plasmids pEXG2D*yecS-fliY* and pEXG2D*algG* as previously described [27, 29, 30].

### Experimental evolution

The experiment was performed using the strains PA190A (competitive), PA190B (coexisting) and SA190. *P. aeruginosa* strains experimentally evolved for approximately 240 generations in the presence or in the absence of *S. aureus* using a cross-streak assay on TSA. The number of generations was estimated by resuspending the streak before and after the step of 24h incubation in sterile medium and plating on TSA for CFU counting. *P. aeruginosa* strains were cultivated in monoculture in a vertical streak, or in co-culture by crossing the *P. aeruginosa* streak by a streak of *S. aureus* (Fig. S2). The resulting plate was incubated 24h at 37°C. For 30 days, subcultures were performed daily: (i) a fresh streak of the ancestral *S. aureus* SA190 strain was made on a new TSA plate and (ii) a streak of *P. aeruginosa* subcultured either from the monoculture streak or from the center of the co-culture cross-streak. Every five days, the evolving *P. aeruginosa* were isolated from the monoculture streak and the center of the co-culture cross-streak by plating on Cetrimide agar. The interaction state of the evolving *P. aeruginosa* was then tested with the ancestral *S. aureus* SA190 strain by growth inhibition tests on plates as described previously [24, 27]. At the end of the experiment, the evolved *P. aeruginosa* strains were isolated and stored at -80°C for phenotypic characterization and sequencing. The experiment was performed in 10 replicates, resulting in 40 evolved *P. aeruginosa* strains: 10 evolved in monoculture (named M1-M10) and 10 evolved in co-culture (named C1-C10) for each of the ancestral strains PA190A and PA190B.

### Bacterial whole genome sequencing and annotation

The genomic DNA of the 24 *P. aeruginosa* clinical CF strains and the 20 strains evolved from the ancestral PA190A strain were sequenced using Illumina Miseq, Nextseq 500, or Novaseq 6000 as detailed in supplementary data (Table S3). Genomes were assembled, sequence typed and annotated as detailed in supplementary data.

### Global phylogenetic analysis, gene analysis and genome-wide association study

For the phylogenetic analysis, the PAO1 strain served as the reference genome. To introduce PA14 strain in the analysis, simulated raw sequencing reads were generated using mason2 v2.0.9 (available at: https://github.com/seqan/seqan/tree/main/apps/mason2), producing 2.5 million 150 bp paired-end reads representative of NextSeq 500 sequencing technology. Each set of trimmed reads was subsequently mapped using Snippy v4.6.0 (available at: https://github.com/tseemann/snippy). The resulting phylogenetic tree was inferred using FastTree v2.1.11 [31] following recombination filtering by Gubbins v3.3.5 [32] and visualized with iTOL v6.9.0 [33]. Based on this tree and SNP calling results, a shared heritable trait independent of genetic background was quantified using Pagel’s lambda. To confirm the presence of a phylogenetic signal, the observed Pagel’s lambda value was compared to a distribution generated from 5000 permutations in which interaction types among strains were randomly shuffled.

Three comprehensive analyses focusing on single nucleotide polymorphisms (SNPs), gene content, and k-mers were conducted on 23 *P. aeruginosa* clinical strains described above, as previously reported [34] (supplementary data).

### Comparison of *P. aeruginosa* Strain Pairs

For the 23 *P. aeruginosa* clinical CF strains isolated from 11 different patients (one patient having 3 PA isolates), each trimmed data set of the coexisting isolate was mapped on the assembled genome of the competitive strain. Variant calling analyses using the same method previously described [34] produced a presence/absence matrix for SNP, insertion, or deletion positions for the whole genome. Results were separated in synonymous, non-synonymous and intergenic regions. Each non-synonymous mutation was associated with a unique cluster identifier via the matrix obtained from the cross-referencing gene identifiers. An additional stage was employed to check for loss of genomic elements. nucleotide position in the competitive reference genome, the number of reads from the coexisting strain mapping at this position was calculated via deeptools v3.5.3 [35]. Loci covered by less than 10 reads (i.e., minimum threshold set in the variant calling analysis to detect a mutation) were intersected with the annotation file of the competitive strain using bedtools v2.31.0 [36]. This provided the gene identifier in the competitive strain. Using the clustering matrix, the gene identifier from the same cluster of the coexisting strain was retrieved. Protein sequences from coexisting and competitive strains were then compared and a list referencing the gene identifiers of different protein sequences was constructed. This list was merged with the other one corresponding to genes affected by non-synonymous mutations. A final matrix was manually constructed which sums up the presence of gene mutations for all the 13 comparisons. Functional enrichment analysis was performed using the R packages clusterProfiler v4.10.1 [37] and pathview v1.42.0 [38], along with the KEGG database (dated 07-11-2024).

The same methodology was used for strains evolved from PA190A, with the complete genome of the ancestral strain serving as the reference.

### Tn-Seq experiment

A Tn-Seq mutant library was constructed in the strain PA235A due to its high receptivity to the conjugation process and its sensitivity to gentamicin, the resistance to which is conferred by the Mariner transposon [39]. The protocol for the construction of Tn-Seq library is detailed in supplementary data.

The PA235 Tn-seq mutant library was exposed to SA235. For this, an overnight preculture of SA235 in BHI medium was transferred into 50 mL tubes and centrifuged at 4000 rpm for 10 minutes. The pellet was suspended in BHI to OD 0.2. For the PA235A Tn-seq library, an OD 0.2 suspension was prepared in BHI from a frozen tube. Cultures were then prepared in Erlenmeyer flasks by mixing 10 mL of each suspension with 10 mL of BHI for monocultures, or by mixing *S. aureus* and *P. aeruginosa* suspensions at a 1:1 ratio for co-cultures. The cultures were incubated at 37°C with shaking at 200 rpm. After 6 hours, the cultures were diluted in sterile BHI to an OD of 0.1 for monocultures and 0.2 for co-cultures and incubated for an additional 6 hours. This subculturing was repeated once more to maintain the cultures in the exponential phase for a total of 18 hours. At t=18h, an equivalent volume of 3 OD was sampled from the mono- and co-cultures and centrifuged at 13.000 rpm for 5 minutes. The pellets were stored at -80°C until genomic DNA extractions.

Sequencing of the Tn-Seq library is detailed in supplementary data. After sequencing, raw reads were treated with cutadapt v3.7 [40] to retain only those containing the mariner inverted left repeat (ACAG GTTG GATG ATAA GTCC CCGGTCTT) and cut the adapter sequence. Trimmed reads were aligned with BWA v0.7.17 software [41] against the PA235A genome. The number of transposon insertions at individual TA dinucleotide sites and at the level of each gene was counted. Gene essentiality was determined by analyzing the datasets with TRANSIT v3.3.19 using the Gumbel and Hidden Markov Model (HMM) methods. The essentiality of genes in one condition compared with another was then studied using the Resampling and Zinb methods [42].Genes with a log_2_fold change > 1 or <-1 and a p-value < 0.05 were conserved. Functional enrichment analysis was performed as previously described.

### Statistics and availability of bioinformatics methods

Graphical representations and statistical analyses were conducted using GraphPad Prism (version 10) and R v4.5.0 [43]. Fisher exact tests were used for proportion comparisons and Wilcoxon-Mann-Whitney tests for distribution comparisons with a threshold of significant p-value set at 0.05. Several R packages were used: ggplot2 v4.0.0 [44], gridExtra v2.3 [45], UpSetR v1.4.0 [46], doParallel v1.0.17 [47], plyr v1.8.9 [48], ggpubr v0.6.1 [49], tidyr v1.3.1 [48], tidyverse v2.0.0 [50], rstatix v0.7.2 [51], ade4 v1.7-23 [52], factoextra v1.0.7 [53], ape v5.8-1 [54], phytools v2.5-2 [55], geiger v2.0.11 [56], Boruta v9.0.0 [57], glmnet v4.1-10 [58], caret v7.0-1 [59].

R-scripts and data files used can be accessed via Sourceforge (https://sourceforge.net/projects/paevol/files/). All docker containers are freely available on DockerHub platform at https://hub.docker.com/u/stapath.

## RESULTS

### *In vitro, P. aeruginosa* evolves spontaneously to coexistence with *S. aureus*

Several studies have suggested that the pathoadaptation of *P. aeruginosa* within the lungs of CF patients favors the establishment of the coexisting state with *S. aureus* [60]. However, the existence of such evolution, as well as its underlying mechanisms, have not yet been directly assessed. To address this gap, we performed experimental evolution using two *P. aeruginosa* isolates, PA190A and PA190B, which were co-isolated from a *P. aeruginosa*-*S. aureus* co-colonized CF patient. Genomic analysis identified only 36 mutations distinguishing PA190B from PA190A (Table S4), indicating that these strains are closely related and likely diverged from a common ancestor within the host. Despite this clonality, the two isolates displayed different interaction states with their co-isolated *S. aureus* strain, SA190. During competition assays on agar, PA190A inhibited *S. aureus* growth, while PA190B showed a coexisting interaction state (Fig. 1A, time 0). The two strains did not differ in other major phenotypic differences, including colony pigmentation, morphology or mucoidy (Table S1).

**Figure 1:**
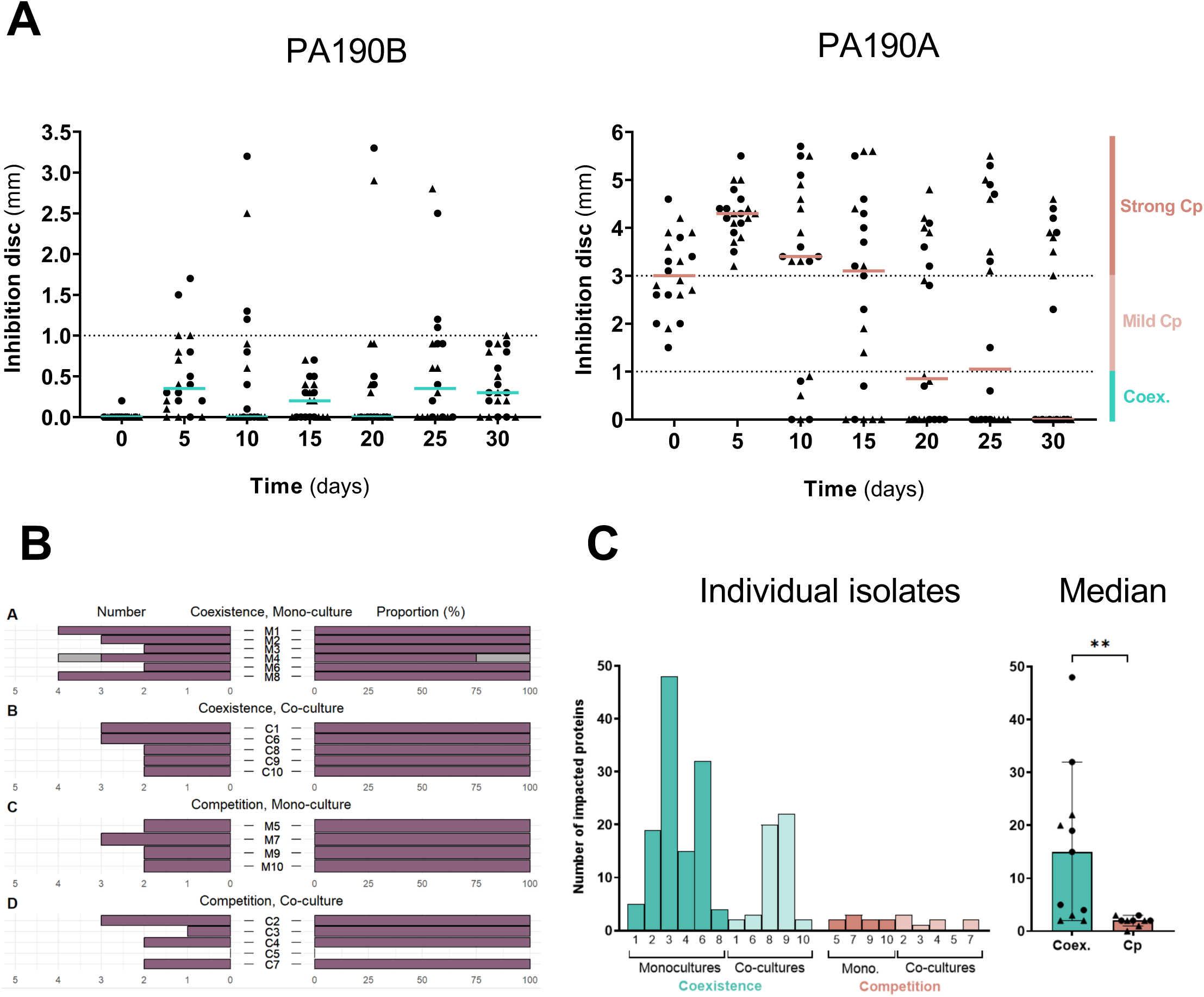
In vitro experimental evolution of *P. aeruginosa*. **A. *S. aureus* growth inhibition during the experimental evolution of *P. aeruginosa*.** The ancestral strains PA190B (coexisting, left panel) and PA190A (competitive, right panel) experimentally evolved in monoculture (circles) or in co-culture with *S. aureus* SA190 (triangles) for 30 days. Every five days, the evolving *P. aeruginosa* strains were isolated and their interaction state with the ancestral *S. aureus* SA190 strain was determined by competition tests on plates. Points represent the size of the inhibition halo of *S. aureus* for evolved isolates from PA190B (left) or from PA190A (right). Horizontal bars represent the median halo size. The dotted line of 1mm disc size defines the threshold between coexistence and competition. The overall procedure is schematized in Fig. S2, and the numeric values are given in Table S5. **B, C. Number and types of mutations identified in the evolved isolates arising from PA190A competitive strain.** At the end of the experiment, the 20 evolved *P. aeruginosa* were isolated and their interaction state with *S. aureus* SA190 was determined by competition tests on plates. Eleven presented a coexistence phenotype while nine conserved a competitive phenotype. Their genomes were sequenced and compared to the ancestral PA190A strain. B. SNP alterations in CDS: number and repartition of non-synonymous (purple) and intergenic (gray) mutations are indicated for each evolved isolate. No synonymous SNP was identified. C. Number of proteins affected for each evolved isolate relative to PA190A. Bars represent the number of proteins per isolate (left), or the median number of proteins ± 95% CI for each interaction state (right). Proteins were compared to those of PA190A and considered affected either due to their complete absence or to a non-synonymous mutation. Details of gene alterations are given in Table S6. ** *P*<0.01, Mann-Whitney test.

In the experimental evolution procedure, both PA190A and PA190B strains evolved in absence or in presence of *S. aureus* SA190 for 30 days (approximately 240 generations) using cross-streak assay on plates (Fig. S2). Every five days, the evolving *P. aeruginosa* were isolated and their interaction status with SA190 was determined by measurement of the size of inhibition halo on agar plate competition test. The evolution process did not markedly affect the interaction state of the isolates derived from the coexisting ancestor PA190B, as all of them conserved a coexisting behavior with SA190 at the end of the experiment. Nonetheless, several isolates transiently displayed a mild competitive behavior (inhibition halo of 1-3mm) throughout the evolution, lowering the proportion of coexisting isolates to 80% (16/20) after 5, 10 and 25 days (Fig. 1A, Table S5). This transient competitive behavior likely reflects population heterogeneity, with coexisting and competitive variants fluctuating in proportion during the experiment.

In contrast, several isolates derived from the competitive PA190A developed a clear coexisting interaction with *S. aureus* (no inhibition halo) from the tenth day of the experiment (3/20 evolving isolates). Coexistence was then observed in an increasing number of isolates, reaching 55% of the isolates (11/20) at the end of the experiment. Coexistence emerged at comparable frequencies in monoculture (6/11) and co-culture (5/11) lineages. This suggests that the initial phenotypic shift toward reduced antagonism can arise from the intrinsic evolutionary dynamics of *P. aeruginosa*. Once established, the coexisting interaction remained stable throughout the remainder of the experiment (Fig. 1A, Table S5). While the presence of *S. aureus* did not appear to be the primary driver for the emergence of coexistence in this *in vitro* model, its impact on the long-term fitness and stability of these lineages within a more complex niche remains to be fully elucidated.

### Quorum Sensing disruption underlies the establishment of coexistence *in vitro*

To identify the genetic factors involved in the establishment of coexistence, we sequenced the genomes of the twenty *P. aeruginosa* isolates derived from the competitive ancestor PA190A: the eleven that had shifted to coexistence during the evolution experiment, and the nine that retained a competitive phenotype. Genomes of the evolved isolates were compared to that of the ancestral strain PA190A. All evolved isolates showed genome size reduction, which appeared more pronounced in most isolates that retained a competitive behavior (Fig. S4A). We focused on SNPs in coding sequences and found between 0 and 4 non-synonymous or intergenic mutations per isolate (Fig. 1B). We also assessed the coding sequence content of each genome, considering gene deletion or truncation events. In total, we identified 83 genes affected by either SNP, deletion or truncation within the evolved isolates (Table S6). Importantly, the number of altered genes was significantly greater in isolates that had evolved towards coexistence (median = 15 per isolate) than in isolates that had retained their competitive behavior (median = 2) (Fig. 1C), suggesting that the transition to coexistence was favored by an accumulation of genetic alterations in *P. aeruginosa* genome.

To identify the genetic mechanisms driving this transition, we investigated the mutations present specifically in the eleven isolates which developed coexistence. The QS regulator *lasR* was altered in 91% (10/11) of these isolates (Table 1). Consistently, these isolates displayed a characteristic green pigmentation and surface sheen, typical of *lasR* loss-of-function mutations [61]. None of the evolved *P. aeruginosa* that retained a competitive behavior presented such mutation or pigmentation, suggesting that the genetic alteration of *lasR* was most likely responsible for the establishment of coexistence *in vitro*. However, one isolate that had evolved towards coexistence did not carry any alteration in *lasR* but instead in another QS regulator, *mvfR*. Other genes were also frequently and specifically altered in coexisting isolates: *tonB2* encoding a membrane protein likely involved in iron acquisition [62], *cobJ* encoding a precorin-3 methylase, *ompJ* encoding an efflux pump, PA2110 and PA5037 encoding two hypothetical proteins, and *eatR* encoding a regulator of ethanolamine catabolism (Table 1).

**Table 1:**
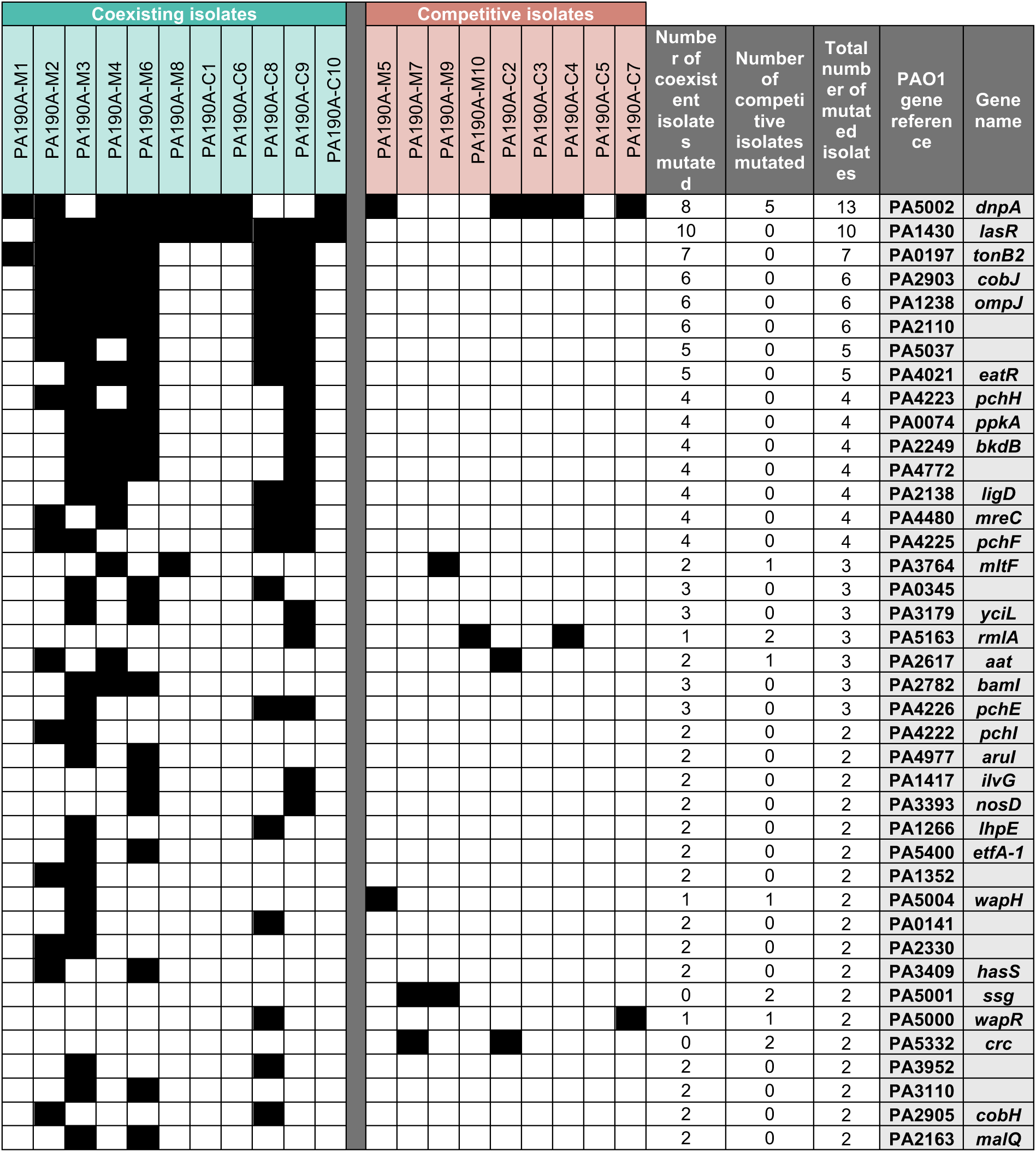
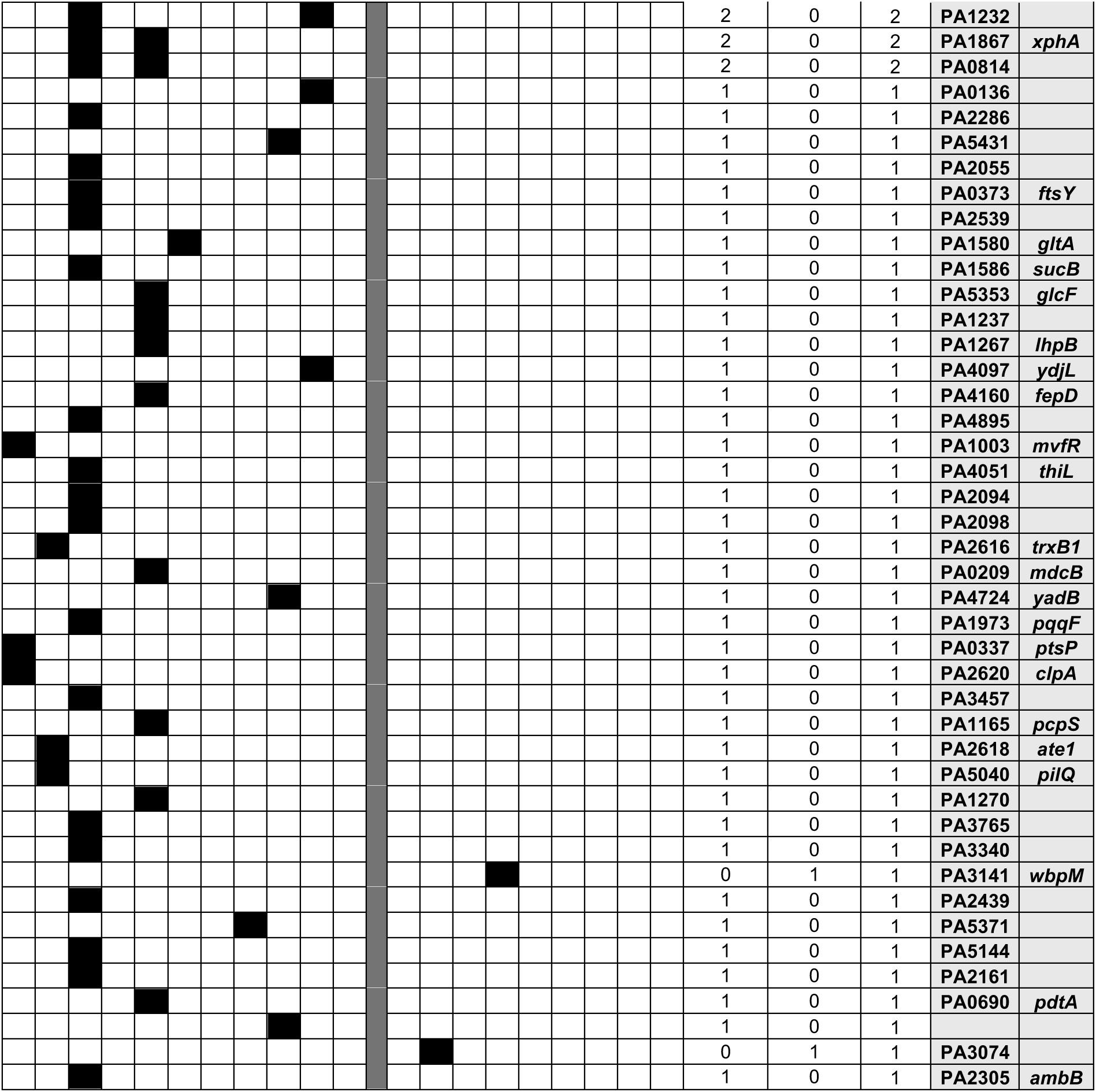
Identification of the genes altered in evolved isolates. The ancestral strain PA190A (competitive) was experimentally evolved in monoculture (M) or in co-culture (C) with *S. aureus* SA190 for 30 days (Fig. S2). At the end of the experiment, the 20 evolved *P. aeruginosa* were isolated and their interaction state with *S. aureus* SA190 was determined by competition tests on plates. Eleven isolates presented a coexisting interaction state (on the left side of the table), whereas 9 remained in the initial competitive interaction (on the right side). Their genomes were sequenced and compared to the ancestral PA190A strain to determine gene alterations. The black squares indicate the strains for which a gene alteration has been identified. The number of isolates affected is indicated as well as the number and gene name according to the PAO1 nomenclature. Supplementary information is given in Table S6.

We next assessed whether the mutations observed in coexisting isolates from our experimental evolution overlapped with those found in the clinical strain PA190B. Previous genomic comparisons identified 36 mutations in PA190B in comparison to PA190A (Table S4). None of these mutations were found in the twenty *P. aeruginosa* isolates evolved *in vitro* (Table S6). This indicates that the selective forces operating *in vivo* and *in vitro* drive *P. aeruginosa* along distinct mutational pathways. Furthermore, *lasR* was not mutated in PA190B, indicating that coexistence can be established through alternative genetic routes *in vivo*.

### Maintenance of coexistence requires amino acids and thiamine biosynthesis but is impaired by carbon metabolism

Having highlighting that QS disruption is the primary driver of coexistence establishment *in vitro*, we next sought to identify genes required for *P. aeruginosa* to maintain this interaction state. These two processes likely involve distinct genetic determinants: establishment is induced by the loss of anti-staphylococcal virulence, while maintenance involves adaptation to a shared nutritional environment.

To address this, we used the Transposon-sequencing approach [63] to identify so-called essential or deleterious genes of *P. aeruginosa* during its interaction with *S. aureus*. The strain PA235A, isolated from a *P. aeruginosa-S. aureus* co-colonized CF patient and displaying a stable coexisting behavior with its co-isolated *S. aureus* strain SA235, was chosen for this experiment. This strain was preferred to the previous PA190B due to its sensitivity to gentamicin and its high receptivity to the conjugation process, which enabled the construction of a library of 680 000 Transposon mutants, a density optimal for the Tn-seq approach (see Methods). The library was cultured for 19 generations under exponential growth, either in monoculture or co-culture with SA235. The mutant presence in the resulting cultures was then assessed by sequencing, and their frequencies in mono- and co-culture compared using the Resampling and Zinb methods (Table S7). Together, these analyses identified 24 genes whose mutant fitness differed between mono- and co-culture, 15 of which were detected by both methods (Table 2).

**Table 2:** Genes involved in the maintenance of *P. aeruginosa* PA235A in coexistence with *S. aureus* SA235. For each gene, the Fold Change (FC) comparing the number of transposon insertions in co-culture versus monoculture was determined using the Zinb and Resampling methods. Only genes with log_2_ FC <-1 or >+1and p-value < 0.05 were conserved. Associated functions were determined using the KEGG (Kyoto Encyclopedia of Genes and Genomes) Pathway database and the literature. Significant FC are shown in red for increases (genes deleterious to coexistence) and in blue for decreases (genes essential for coexistence). Complete analysis of Tn-seq is presented in Table S7.

| **Gene name** | **PAO1 identifier** | **Gene product** | **Zinb** |  | **Resampling** |  |
|  |  |  | **Log2 FC** | ***P*<sub>adj</sub>** | **Log2 FC** | ***P*<sub>adj</sub>** |
|---|---|---|---|---|---|---|
| *zwf* | PA3183 | Glucose-6-phosphate 1-dehydrogenase | 2.718 | <1.0E-6 | 3.27 | <1.0E-6 |
| *polA* | PA5493 | DNA polymerase I | 2.205 | 0.000009 | 2.65 | <1.0E-6 |
| *oprM* | PA0427 | Outer membrane protein OprM precursor | 1.843 | <1.0E-6 | 2.77 | <1.0E-6 |
| *bioF* | PA0501 | 8-amino-7-oxononanoate synthase | 1.408 | 0.0018 | 0.43 | 1E+00 |
| *aceE* | PA5015 | Pyruvate dehydrogenase | 1.264 | <1.0E-6 | 1.65 | <1.0E-6 |
| *edd* | PA3194 | Phosphogluconate dehydratase | 1.074 | 0.012 | 1.8 | 0.021 |
| - | PA0371 | Hypothetical protein | 1.066 | 0.0084 | 1.76 | <1.0E-6 |
| *cbrA* | PA4725 | two-component sensor CbrA | 1.065 | 0.0024 | 1.06 | <1.0E-6 |
| *bioA* | PA0420 | Adenosylmethionine-8-amino-7-oxononanoate aminotransferase | 1.055 | 0.00011 | 1.89 | <1.0E-6 |
| *ptsP* | PA0337 | Phosphoenolpyruvate-protein phosphotransferase PtsP | 0.934 | 0.000006 | 1.31 | 0.0039 |
| *eda* | PA3181 | 2-keto-3-deoxy-6-phosphogluconate aldolase | 0.795 | 0.071 | 2.11 | 0.049 |
| *glpD* | PA3584 | Glycerol-3-phosphate dehydrogenase | 0.779 | 0.034 | 1.17 | <1.0E-6 |
| - | PA1767 | Hypothetical protein | 0.74 | 0.012 | 1.34 | 0.026 |
| *rep* | PA5296 | ATP-dependent DNA helicase Rep | 0.673 | 0.000009 | 1.14 | <1.0E-6 |
| *sth* | PA2991 | Soluble pyridine nucleotide transhydrogenase | -0.454 | 0.00011 | -1.34 | <1.0E-6 |
| *serA* | PA0316 | D-3-phosphoglycerate dehydrogenase PHGDH | -0.652 | 0.02 | -1.31 | 0.016 |
| *dcd* | PA3480 | Putative deoxycytidine triphosphate deaminase | -1.014 | 0.000001 | -2.29 | <1.0E-6 |
| *aspC* | PA3139 | Putative amino acid aminotransferase | -1.655 | 0.00056 | -1.74 | 0.015 |
| *thiD* | PA3975 | Phosphomethylpyrimidine kinase | -1.694 | 0.16 | -3.26 | 0.016 |
| *tusA* | PA1006 | Conserved hypothetical protein | -1.786 | 0.0026 | -3.59 | 0.016 |
| *thrC* | PA3735 | Threonine synthase | -2.017 | <1.0E-6 | -3.19 | <1.0E-6 |
| *mutT* | PA4400 | Putative pyrophosphohydrolase | -2.291 | <1.0E-6 | -4.38 | <1.0E-6 |
| *hom* | PA3736 | Homoserine dehydrogenase | -2.914 | <1.0E-6 | -3.51 | <1.0E-6 |
| *thiG* | PA0381 | Thiamine biosynthesis protein 2C thiazole moiety | -3.04 | <1.0E-6 | -4.68 | <1.0E-6 |

Across the 24 genes identified, ten were classified as essential for coexistence, as the number of detected mutants was 2.5 to 25 times lower in co-culture than in monoculture (Table 2). These genes are involved in the metabolism of various molecules, such as sulphur (*tusA*) or nicotinate (*sth*). Two metabolic pathways were prominently represented among essential genes (Fig. 2): the biosynthesis of the amino acids threonine (*thrC*, *hom*), serine (*serA*), tyrosine (*aspC*) and the metabolism of thiamine (*thiG*, *thiD*). Interestingly, *mutT* involved in DNA repair and essential in our conditions, shares a high sequence homology with *thiE* and is suspected of also being involved in thiamine synthesis [64]. Fourteen genes were identified as deleterious to the survival of *P. aeruginosa* in the presence of *S. aureus*, with a frequency of mutants 2 to 9.2 times higher in co-culture than in monoculture (Table 2). These genes are involved in more diverse functions, such as sensing (*cbrA*), transport (*oprM*), DNA synthesis and repair (*polA, dcd*, *rep*) and biotin synthesis (*bioA*, *bioF*). Carbon metabolism was also affected, with multiple genes channeling glucose or pyruvate (*aceE*, *ptsP*, *glpD*, *zwf*, *edaA*, *edd*) into the TCA cycle (Fig. 2).

**Figure 2:**
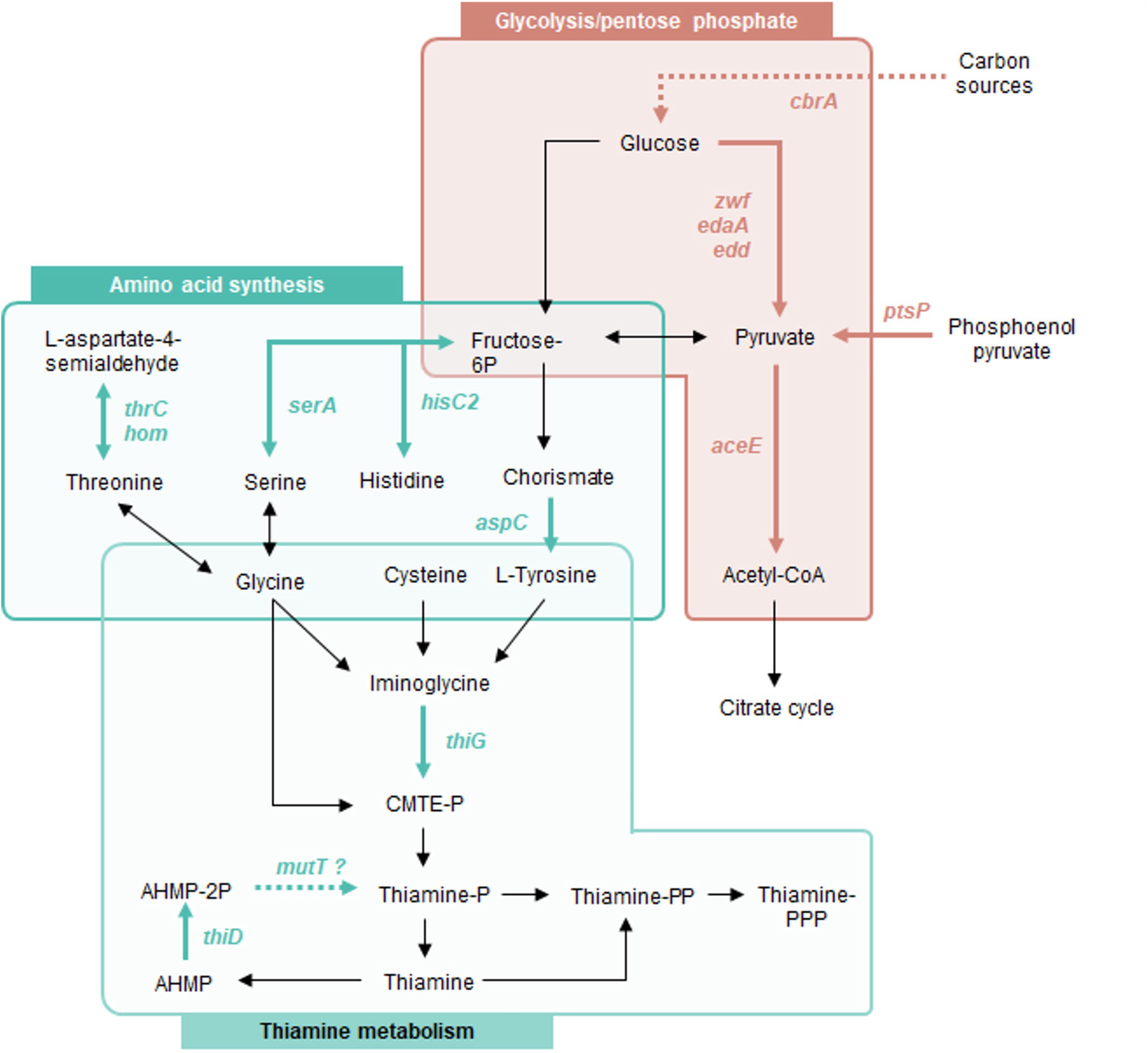
Metabolic pathways essential (blue) or deleterious (red) to the maintenance of *P. aeruginosa* PA235A in coexistence with *S. aureus* SA235. The metabolic pathways were constructed from the KEGG Pathway database and the literature. The complete list of essential and deleterious genes is provided in Table 2. AHMP: 4-amino-5-hydroxymethyl-2-methylpyrimidine; CMTE: 2-(2-carboxy-4-methyl-thiazol-5-yl) ethyl phosphate; P = phosphate.

Notably, none of the 24 genes identified by Tn-seq as essential or deleterious were involved in QS, consistent with the view that QS disruption promotes the establishment of coexistence but does not influence *P. aeruginosa* fitness once this state is established. These results indicate that the establishment and maintenance of coexistence are genetically distinct processes: while the former depends on the attenuation of QS-controlled virulence, the latter involves rewiring of central carbon and amino acid metabolism, possibly reflecting adaptation to the nutritional constraints of a polymicrobial environment.

### *In vivo* evolution reveals heterogeneous mutational trajectories converging on shared functional pathways

Experimental evolution and Tn-seq approaches indicated that the coexistence interaction state is associated with rewiring of QS and central metabolism in *P. aeruginosa*. To explore this hypothesis and identify additional factors contributing to coexistence *in vivo*, we performed genomic comparisons on eleven sets of competitive and coexisting strains of *P. aeruginosa*. Each set was isolated from a unique CF patient co-colonized with *P. aeruginosa* and *S. aureus* for at least two years. Each set consisted of two or three *P. aeruginosa* isolates (23 in total, 11 duo and 1 trio), presenting a different interaction state with their co-isolated strain of *S. aureus*, as determined by competition tests (Table S1).

In a first approach, the genomes were sequenced and compared to the PAO1 reference. Phylogenetic analyses revealed that the competitive and coexisting *P. aeruginosa* isolates recovered from the same patient clustered together, suggesting that they are closely related and share a common ancestor (Fig. 3). We then investigated the genomic elements discriminating coexisting and competitive isolates using a combination of global approaches across the 23 *P. aeruginosa* genomes. We first tested whether the interaction phenotype exhibited a phylogenetic signal using Pagel’s λ, which quantifies the extent to which covariance in the phenotype is explained by phylogenetic relatedness. A total of 130 062 SNPs were identified among the 23 *P. aeruginosa* genomes using PAO1 as reference. We found the λ value of the global data set to be above the mean value calculated through 5000 random permutations (Fig. S3G), indicating that there is no relevant phylogenetic signal discriminating coexisting and competitive phenotypes in our dataset. Similarly, neither gene content analysis (PCA (Fig. S3D-F), LASSO regression (Fig. S3H)) nor k-mer-based GWAS could discriminate coexisting from competitive strains. Gene content variance was primarily structured by sequence type membership (Fig. S3F), consistent with the high phylogenetic diversity of the clinical collection. The consistent absence of a discriminant signal across SNP, gene, and k-mer levels indicates that coexistence is not associated with a conserved genomic signature, and instead arises through diverse, patient-specific evolutionary trajectories.

**Figure 3:**
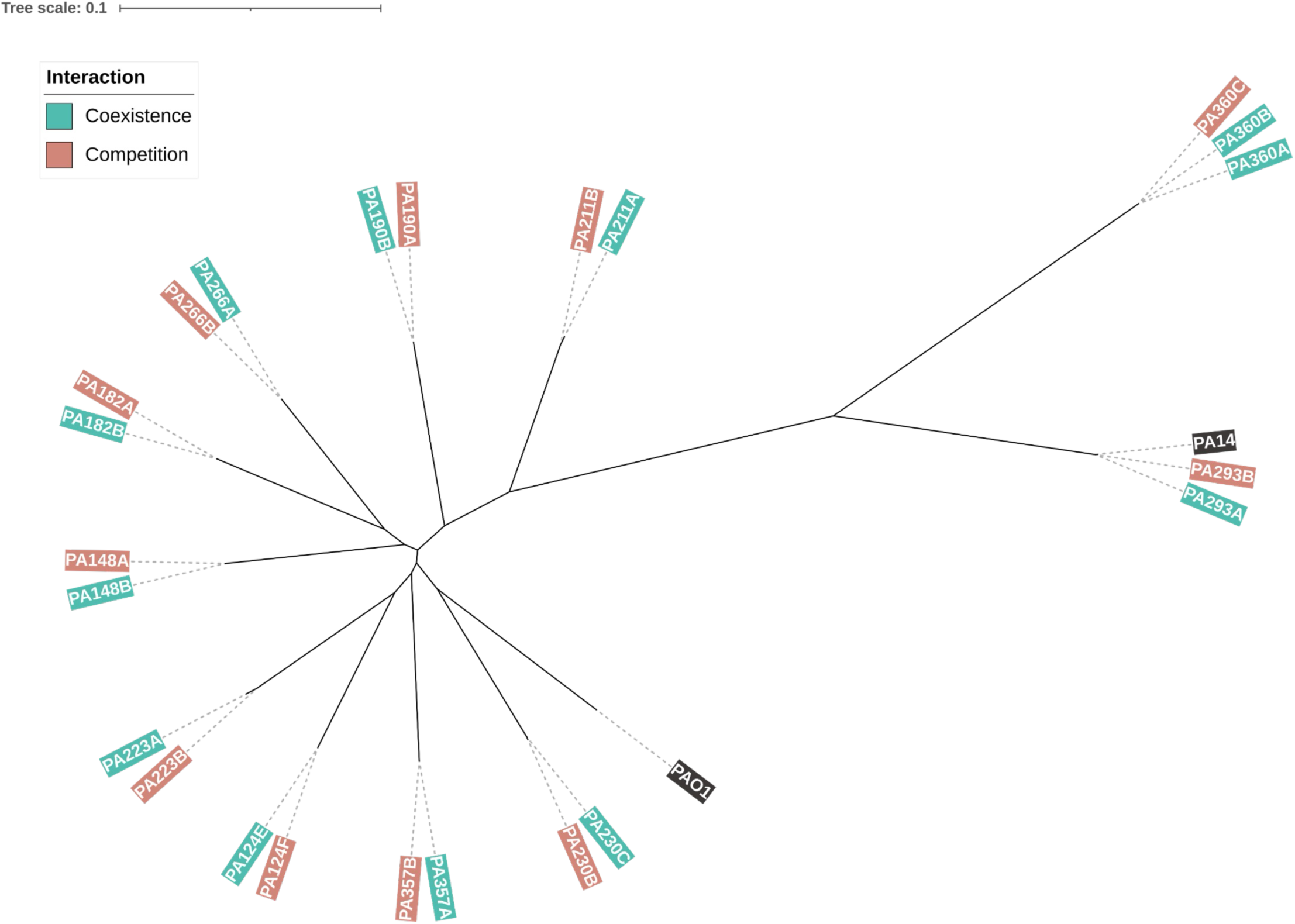
Phylogenetic tree of the 23 CF *P. aeruginosa* clinical strains used in this study. Phylogenetic analysis using a maximum likelihood approximation based on the SNPs identified through the conserved core genome of the 23 *P. aeruginosa* strains and both the PAO1 and PA14 reference strains. Branch lengths are proportional to substitutions per site (scale bar = 0.1). Coexisting isolates are shown in green, competitive isolates in red.

We subsequently employed a more targeted approach, comparing each coexisting isolate to its competitive counterpart within the same patient set. In most cases, the coexisting strain has a smaller genome than the competing one (10 pairs), except for two pairs in which the competing strain has a smaller genome (PA124 and PA266). Differences in genome size remain moderate (between 0.5 and 56 kb), except for the strains of the PA360 trio, in which deletions > 170 kb were found in the coexisting strains (Fig. S4B, Table S3). The frequency of smaller mutational events was highly variable between sets, ranging from four SNPs or indels in PA124E to 1077 in PA223A. Nearly all coexisting isolates carried non-synonymous, synonymous and intergenic mutations, albeit in different proportions (Fig. 4A). Synonymous mutations were less frequent than non-synonymous mutations in ten out of the twelve coexisting isolates, consistent with positive selection mechanisms acting on coding regions.

**Figure 4:**
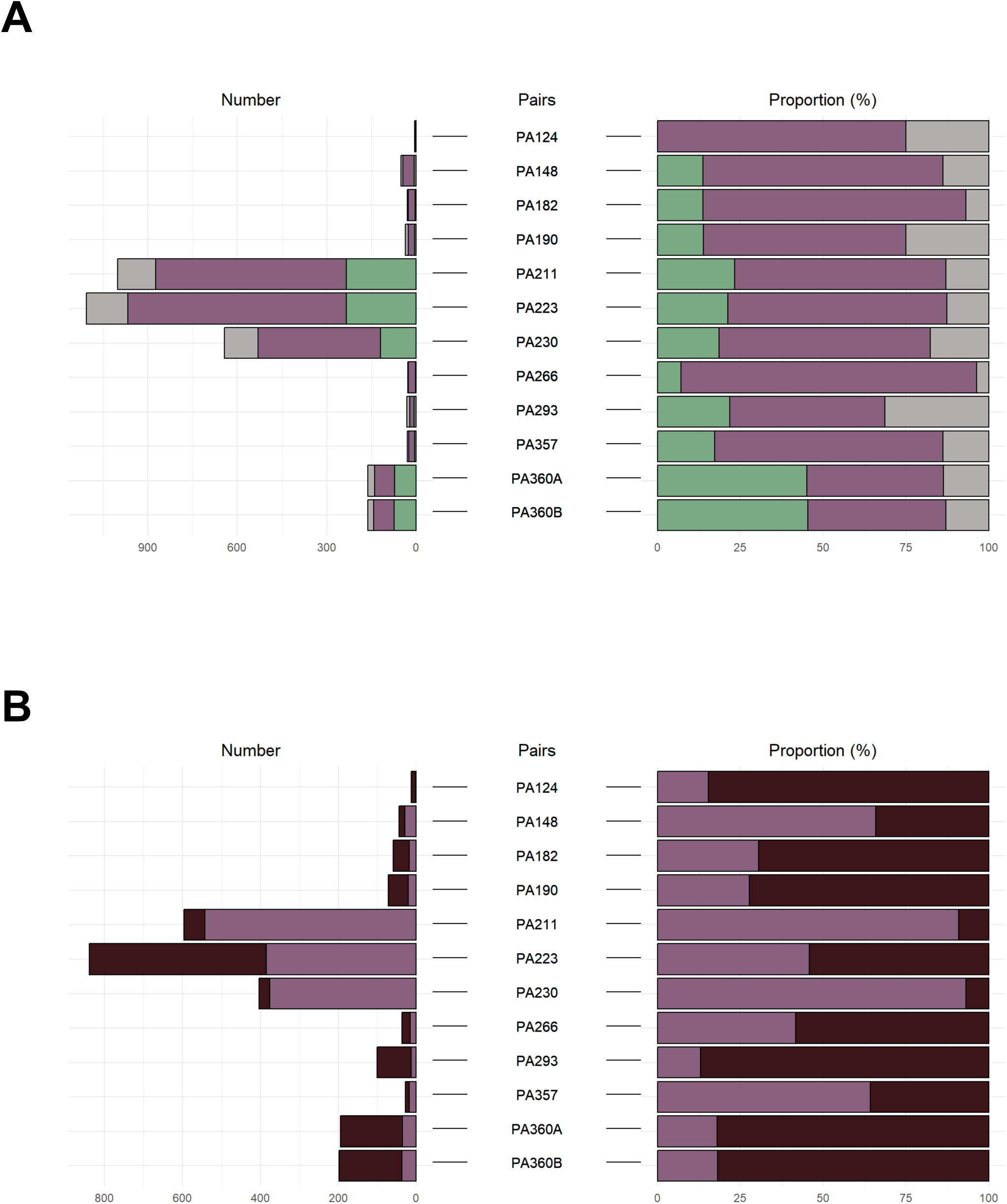
Genomic alteration identified in clinical *P. aeruginosa* coexisting isolates in comparison to competitive ones. **A. Number and types of SNP.** The genome of the coexisting isolate was mapped on the genome of the competitive isolate to determine the genetic alterations: non-synonymous mutations in purple, synonymous in green, intergenic mutations in grey. **B. Number of affected genes.** Gene sequences from coexisting strains were compared to competitive ones for each pair and considered affected either due to their absence or truncation (dark purple) or to a non-synonymous mutation (purple). Details of gene alterations are given in Table S8.

Finally, we used a gene presence/absence analysis to quantify the number of impacted genes in each coexisting isolate in comparison to their competitive counterpart (Fig. 4B). This number ranged from 13 to 839 mutated genes depending on the coexisting-competitive pair compared. Across all sets, 2032 genes were impacted, of which 1573 were mutated in only one strain pair, and 385 in only two pairs (Table S8). In contrast, we found few genes to be mutated in several coexisting isolates. The *lasR* gene was impacted in 8/12 coexisting isolates, reinforcing its role in the coexistence phenotype. The *yecS-fliY* operon was also frequently mutated, with mutations accumulating in *yecS* (7/12 isolates) or *fliY* (1/12). Additionally, the gene encoding AlgG, an alginate C5-mannuronan-epimerase involved in alginate biosynthesis, was impacted in 5 of 12 isolates (Table S8). Interestingly, three of the four isolates lacking a *lasR* mutation showed alterations in either *yecS* or *algG*. We therefore investigated the potential role of *yecS-fliY* and *algG* in shaping the competitive behavior of *P. aeruginosa*. To test whether these mutations could account for the shift toward coexistence, we introduced *yecS*-*fliY* or *algG* deletions into the competitive strain PA190A and assessed the resulting interaction with SA190 by competition assays. Neither mutant shifted toward coexistence. Both retained competitive behavior similar to wild-type PA190A (Fig. 5). These results indicate that individual mutations in *yecS-fliY* and *algG* are not sufficient to establish coexistence, consistent with a model in which the phenotype results from the cumulative effect of multiple pathoadaptive alterations.

**Figure 5:**
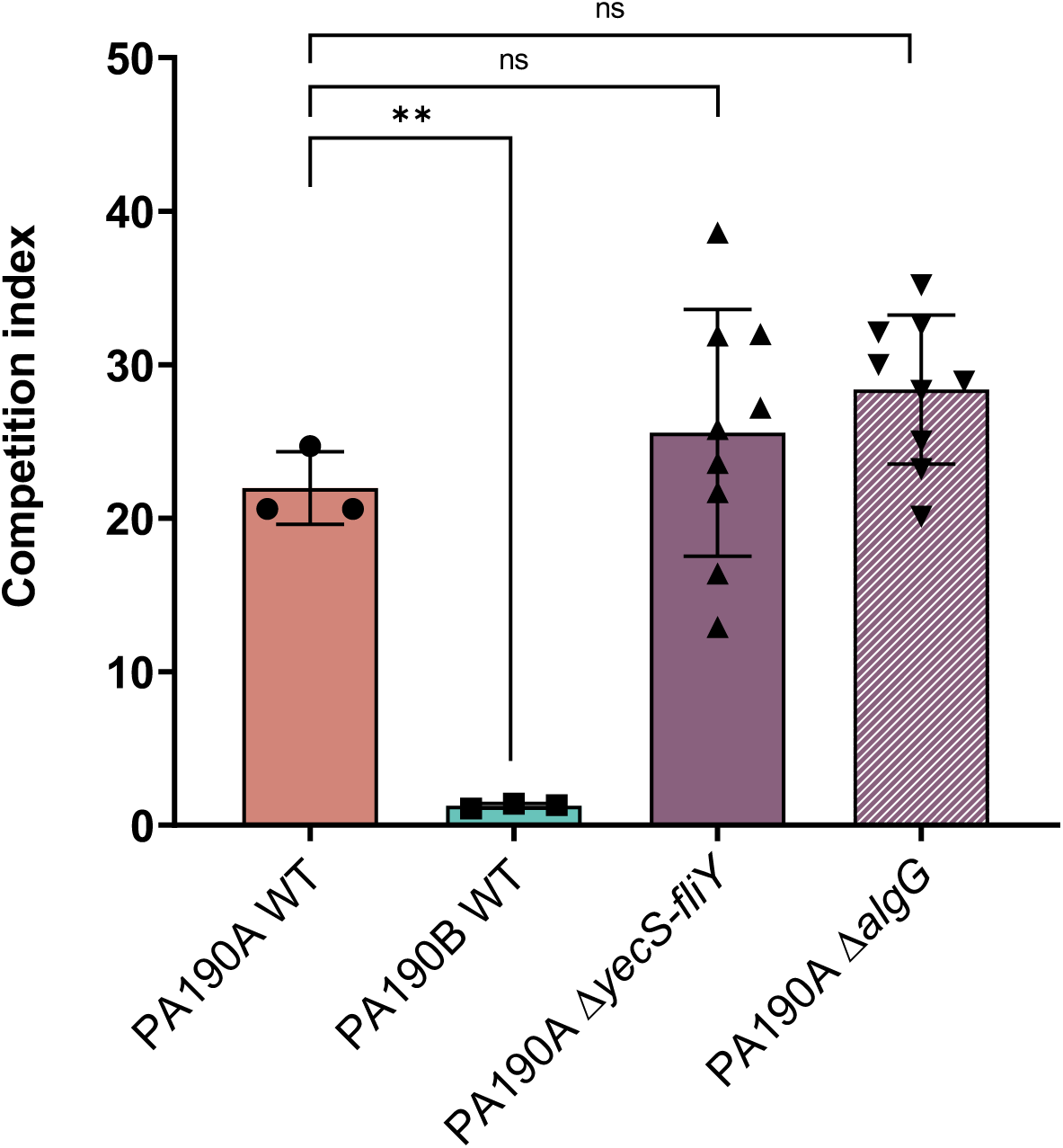
Impact of *yecS* and *algG* gene deletion on *P. aeruginosa* competitive behavior against *S. aureus.* Competition tests were performed between *S. aureus* SA190 and either PA190A WT, PA190B WT, PA190A Δ*yecS-fliY* or PA190A Δ*algG* mutants. *S. aureus* and *P. aeruginosa* bacterial suspensions were dropped on a filter, which was then placed on tryptic soy agar plate. After 24h at 37°C, bacteria were resuspended in PBS and plated on selective agar for CFU counting. Competition index was calculated by dividing *S. aureus* CFU/mL in monoculture over *S. aureus* CFU/mL in co-culture. Bars show the mean competition index of three to nine biological replicates. Ns: not significant, *** *P*_adj_<0.01 (one-way ANOVA with Dunnett’s correction).

While individual gene targets varied across patients, convergence was apparent at the functional pathway level. A total of nine isolates showed alterations of genes involved in the alginate biosynthesis pathway, including *algG* in 5 strains (PA182, PA190, PA211, PA223, PA230), *mucR* (PA223, PA230, PA360A, PA360B) in 4 strains, *mucA* in 3 strains (PA148, PA182, PA293) and *algQ* in 3 strains (PA211, PA223, PA230). Genes from the Mex efflux pump family (*mexA*, *mexB*, *mexC*, *mexD*, *mexE*, *mexF*, *mexH*, *mexL*, *mexR*, *mexS*, *mexW* and *mexY*) were also altered in a total of 9 out of 12 coexisting isolates. Finally, we found the *gyrA* and *gyrB* genes, coding for gyrases, as well as genes from the Rpo family (*rpoA*, *rpoB*, *rpoC*, *rpoN* and *rpoS*) altered in 8 out of 12 strains (Tables 3 and S8).

When comparing the list of mutations identified by the Tn-seq approach with those detected *in vivo*, 7 genes appear, but only in 1 or 2 couples. Thus, with the exception of *lasR*, the genes and pathways identified *in vivo* did not overlap with those detected by experimental evolution or Tn-seq, underscoring that the selective pressures operating within the CF lung, including antibiotic exposure, immune responses, and spatial heterogeneity, drive distinct evolutionary trajectories compared to *in vitro* conditions.

## DISCUSSION AND PERSPECTIVES

In this study, we sought to determine the genetic basis of the transition from competitive to coexisting interaction state between *P. aeruginosa* and *S. aureus* in CF airways. Previous work from our group and others has shown that *P. aeruginosa* can either outcompete *S. aureus* or, alternatively, adopt a coexistence state that can be beneficial for both species [24, 25, 27, 65–67]. Several studies have suggested that this coexistence may arise through the evolution of initially competitive strains during chronic infection [20, 22]. Multiple observations from our work support the idea that coexisting *P. aeruginosa* strains derive from competitive ancestors. Indeed, paired competitive and coexisting isolates from the same CF patient shared a common phylogenetic ancestor (Fig. 3) and differed by an enrichment of non-synonymous mutations in coexisting strains, consistent with positive selection (Fig. 4A). In addition, in our experimental evolution framework, the competitive PA190A isolate spontaneously evolved toward coexistence in more than half (55%) of the independent lineages, and once established, this phenotype remained stable (Fig. 1A).

Both *in vitro* and *in vivo* approaches converged on a central role for quorum-sensing disruption, particularly *lasR*, in promoting coexistence. The LasR regulon controls the production of key anti-staphylococcal factors, including LasA protease, phenazines, and HQNO [68], and its inactivation is therefore expected to relieve competitive pressure on *S. aureus*. Consistent with this, *lasR* was altered in 10 of 11 isolates that evolved toward coexistence *in vitro* (Table 1) and in 8 of 12 coexisting clinical isolates (Table 3). The single *in vitro*-evolved isolate lacking a *lasR* mutation instead carried an alteration in *mvfR* (Table 1), another QS regulator recently found to be implicated in interspecies competitive interactions [69]. These findings support a model in which coexistence between *P. aeruginosa* and *S. aureus* primarily emerges through attenuation of QS-controlled virulence programs.

**Table 3:** Identification of the genes altered in clinical coexisting strains in comparison to competitive ones. The genomes of 12 sets of coexisting and competitive *P. aeruginosa* strains were sequenced. For each set, the genome of the coexisting strain was compared to the genome of the competitive strain to determine alteration of gene sequences. Black boxes indicate gene alteration in the coexisting isolate. Only the genes impacted in three or more strain pairs are presented here. The complete list of altered genes is shown in Table S8.

| **Coexisting isolates** |  |  |  |  |  |  |  |  |  |  |  |  |  |  |
| PA124 | PA148 | PA182 | PA190 | PA211 | PA223 | PA230 | PA266 | PA293 | PA357 | PA360A | PA360B | **Number of strains altered** | **PAO1/ PA14 gene identifier** | **Gene name** |
|---|---|---|---|---|---|---|---|---|---|---|---|---|---|---|
|  |  |  |  |  |  |  |  |  |  |  |  | 8 | **PA1430** | ***lasR*** |
|  |  |  |  |  |  |  |  |  |  |  |  | 7 | **PA0313** | ***yecS*** |
|  |  |  |  |  |  |  |  |  |  |  |  | 5 | **PA3545** | ***algG*** |
|  |  |  |  |  |  |  |  |  |  |  |  | 5 | **PA0426** | ***mexB*** |
|  |  |  |  |  |  |  |  |  |  |  |  | 5 | **PA1436** |  |
|  |  |  |  |  |  |  |  |  |  |  |  | 4 | **PA2018** | ***mexY*** |
|  |  |  |  |  |  |  |  |  |  |  |  | 4 | **PA1717** | ***pscD*** |
|  |  |  |  |  |  |  |  |  |  |  |  | 4 | **PA3168** | ***gyrA*** |
|  |  |  |  |  |  |  |  |  |  |  |  | 4 | **PA0429** |  |
|  |  |  |  |  |  |  |  |  |  |  |  | 4 | **PA1713** | ***exsA*** |
|  |  |  |  |  |  |  |  |  |  |  |  | 4 | **PA1973** | ***pqqF*** |
|  |  |  |  |  |  |  |  |  |  |  |  | 4 | **PA1727** | ***mucR*** |
|  |  |  |  |  |  |  |  |  |  |  |  | 3 | **PA3761** | ***nagE*** |
|  |  |  |  |  |  |  |  |  |  |  |  | 3 | **PA14_59250** | ***pilN2*** |
|  |  |  |  |  |  |  |  |  |  |  |  | 3 | **PA3637** | ***pyrG*** |
|  |  |  |  |  |  |  |  |  |  |  |  | 3 | **PA4462** | ***rpoN*** |
|  |  |  |  |  |  |  |  |  |  |  |  | 3 | **PA5373** | ***betB*** |
|  |  |  |  |  |  |  |  |  |  |  |  | 3 | **PA4477** | ***cafA*** |
|  |  |  |  |  |  |  |  |  |  |  |  | 3 | **PA4777** | ***pmrB*** |
|  |  |  |  |  |  |  |  |  |  |  |  | 3 | **PA4231** | ***pchA*** |
|  |  |  |  |  |  |  |  |  |  |  |  | 3 | **PA0670** |  |
|  |  |  |  |  |  |  |  |  |  |  |  | 3 | **PA3217** | ***cyaB*** |
|  |  |  |  |  |  |  |  |  |  |  |  | 3 | **PA3061** | ***pelD*** |
|  |  |  |  |  |  |  |  |  |  |  |  | 3 | **PA4547** | ***pilR*** |
|  |  |  |  |  |  |  |  |  |  |  |  | 3 |  |  |
|  |  |  |  |  |  |  |  |  |  |  |  | 3 | **PA4082** | ***cupB5*** |
|  |  |  |  |  |  |  |  |  |  |  |  | 3 | **PA5199** | ***amgS*** |
|  |  |  |  |  |  |  |  |  |  |  |  | 3 |  |  |
|  |  |  |  |  |  |  |  |  |  |  |  | 3 | **PA1047** |  |
|  |  |  |  |  |  |  |  |  |  |  |  | 3 | **PA0928** | ***gacS*** |
|  |  |  |  |  |  |  |  |  |  |  |  | 3 |  |  |
|  |  |  |  |  |  |  |  |  |  |  |  | 3 | **PA1562** | ***acnA*** |
|  |  |  |  |  |  |  |  |  |  |  |  | 3 | **PA4311** |  |
|  |  |  |  |  |  |  |  |  |  |  |  | 3 | **PA2341** | ***mtlK*** |
|  |  |  |  |  |  |  |  |  |  |  |  | 3 | **PA1429** |  |
|  |  |  |  |  |  |  |  |  |  |  |  | 3 | **PA1636** | ***kdpD*** |
| **Coexisting isolates** |  |  |  |  |  |  |  |  |  |  |  |  |  |  |
| PA124 | PA148 | PA182 | PA190 | PA211 | PA223 | PA230 | PA266 | PA293 | PA357 | PA360A | PA360B | **Number of strains altered** | **PAO1/ PA14 gene identifier** | **Gene name** |
|  |  |  |  |  |  |  |  |  |  |  |  | 3 | **PA4184** | ***souR*** |
|  |  |  |  |  |  |  |  |  |  |  |  | 3 |  |  |
|  |  |  |  |  |  |  |  |  |  |  |  | 3 | **PA4391** |  |
|  |  |  |  |  |  |  |  |  |  |  |  | 3 | **PA5234** |  |
|  |  |  |  |  |  |  |  |  |  |  |  | 3 | **PA2616** | ***trxB1*** |
|  |  |  |  |  |  |  |  |  |  |  |  | 3 | **PA0004** | ***gyrB*** |
|  |  |  |  |  |  |  |  |  |  |  |  | 3 | **PA2233** | ***pslC*** |
|  |  |  |  |  |  |  |  |  |  |  |  | 3 | **PA0705** | ***migA*** |
|  |  |  |  |  |  |  |  |  |  |  |  | 3 | **PA2824** | ***sagS*** |
|  |  |  |  |  |  |  |  |  |  |  |  | 3 | **PA5438** |  |
|  |  |  |  |  |  |  |  |  |  |  |  | 3 | **PA2418** |  |
|  |  |  |  |  |  |  |  |  |  |  |  | 3 | **PA4036** |  |
|  |  |  |  |  |  |  |  |  |  |  |  | 3 | **PA1261** | ***lhpR*** |
|  |  |  |  |  |  |  |  |  |  |  |  | 3 | **PA0929** | ***pirR*** |
|  |  |  |  |  |  |  |  |  |  |  |  | 3 |  |  |
|  |  |  |  |  |  |  |  |  |  |  |  | 3 | **PA5052** |  |
|  |  |  |  |  |  |  |  |  |  |  |  | 3 | **PA3853** |  |
|  |  |  |  |  |  |  |  |  |  |  |  | 3 | **PA1623** |  |
|  |  |  |  |  |  |  |  |  |  |  |  | 3 | **PA4266** | ***fusA1*** |
|  |  |  |  |  |  |  |  |  |  |  |  | 3 | **PA1703** | ***pcrD*** |
|  |  |  |  |  |  |  |  |  |  |  |  | 3 | **PA0763** | ***mucA*** |
|  |  |  |  |  |  |  |  |  |  |  |  | 3 | **PA4398** |  |
|  |  |  |  |  |  |  |  |  |  |  |  | 3 | **PA1677** |  |
|  |  |  |  |  |  |  |  |  |  |  |  | 3 | **PA2426** | ***pvdS*** |
|  |  |  |  |  |  |  |  |  |  |  |  | 3 | **PA4600** | ***nfxB*** |
|  |  |  |  |  |  |  |  |  |  |  |  | 3 | **PA3141** | ***wbpM*** |
|  |  |  |  |  |  |  |  |  |  |  |  | 3 | **PA4661** | ***pagL*** |
|  |  |  |  |  |  |  |  |  |  |  |  | 3 |  |  |
|  |  |  |  |  |  |  |  |  |  |  |  | 3 | **PA5255** | ***algQ*** |
|  |  |  |  |  |  |  |  |  |  |  |  | 3 | **PA1433** |  |
|  |  |  |  |  |  |  |  |  |  |  |  | 3 | **PA4269** | ***rpoC*** |
|  |  |  |  |  |  |  |  |  |  |  |  | 3 | **PA4586** |  |
|  |  |  |  |  |  |  |  |  |  |  |  | 3 | **PA5565** | ***gidA*** |
|  |  |  |  |  |  |  |  |  |  |  |  | 3 | **PA4270** | ***rpoB*** |
|  |  |  |  |  |  |  |  |  |  |  |  | 3 | **PA3878** | ***narX*** |
|  |  |  |  |  |  |  |  |  |  |  |  | 3 | **PA5210** | ***hxrA*** |
| **#** | **#** | **#** | **#** | **#** | **#** | **#** | **#** | **#** | **#** | **#** | **#** | **Total number of altered genes** |  |  |

However, the mutational profiles of coexisting clinical isolates differed markedly from those of *in vitro*-evolved strains (Table S6, Table S8), and genome-wide association analyses failed to identify a conserved genomic signature of coexistence across patients. This broad heterogeneity likely reflects the complex and fluctuating selection pressures operating in the CF lung, where nutrient gradients, oxygen limitation, host inflammation, antibiotic exposure, and spatial structure generate complex and fluctuating selection pressures [1, 2], which are difficult to reproduce experimentally. Moreover, the CF airway constitutes a highly heterogeneous ecosystem that can foster diversification into specialized subpopulations of *P. aeruginosa* with distinct genotypes and phenotypes [2, 6, 14]. Consistently, recent experimental evolution studies in artificial sputum medium identified pathoadaptive genes distinct from those found in our study [70, 71].The absence of a universal genetic signature indicates that coexistence is a phenotypic outcome that can be reached through multiple, patient-specific evolutionary routes, a finding consistent with the concept of convergent phenotypic evolution through diverse genetic mechanisms.

Our data further indicate that the establishment and maintenance of coexistence are genetically distinct processes. None of the 24 genes identified by Tn-seq as essential or deleterious during coexistence were QS-related, and they did not correspond to genes altered in the majority of coexisting clinical isolates (Table 2, Table 3). Instead, the Tn-seq screen highlighted metabolic constraints on *P. aeruginosa* fitness during co-culture, with amino acid biosynthesis and thiamine metabolism being required and glucose catabolism through the Entner-Doudoroff pathway being deleterious (Fig. 2). Although the Tn-seq screen was performed on a single strain (PA235A), these results suggest that once coexistence is established through virulence attenuation, *P. aeruginosa* must adapt its central metabolism to persist in a polymicrobial environment. This highlights that the coexistence phenotype is not merely a passive state of reduced virulence, but a complex ecological adaptation. While QS-disruption provides the entry point into coexistence, the metabolic rewiring identified by Tn-seq represents the necessary optimization for *P. aeruginosa* to successfully share the nutritional landscape with *S. aureus*.

Beyond individual gene mutations, functional pathway analysis of clinical isolates revealed recurrent alterations in alginate biosynthesis, Mex efflux pumps, gyrases, and RNA polymerase subunits (Table 3). The genomic analysis conducted is correlative, and the causal contribution of individual mutations to coexistence *in vivo* remains to be established. However, many of these genes (*lasR*, *mucA*, *algG*, *gyrAB*, *rpoN*, Mex family members) have been independently identified as pathoadaptive in longitudinal CF studies [9, 13], suggesting that the coexistence phenotype arises largely as a consequence of the broader pathoadaptive program of *P. aeruginosa* within the CF lung. Consistently, the *yecS-fliY* operon, mutated in 7 of 12 coexisting isolates and previously reported in two independent longitudinal studies [7, 8], and *algG*, whose mutations may reduce anti-staphylococcal factor production through modulation of alginate biosynthesis [8, 72], were not individually sufficient to establish coexistence in our knock-out experiments (Fig. 5). This result is expected under a model of cumulative pathoadaptive evolution, where the coexistence phenotype depends on the combined effect of multiple alterations that may depend on the genetic background. Indeed, the knock-out experiments were limited to one genetic background (PA190A) and we cannot exclude that in another genetic background, these deletions may have a stronger effect.

These observations raise the question of whether coexistence is a phenotype directly selected by the presence of *S. aureus*, or a side-effect of the broader pathoadaptive evolution of *P. aeruginosa* within CF airways. Our experimental evolution data favor the latter interpretation: *P. aeruginosa* evolved toward coexistence at comparable frequencies in monoculture and co-culture (Fig. 1A), and the emergence of *lasR* loss-of-function mutants, a well-documented phenomenon in *P. aeruginosa* populations [73], may promote coexistence even in the absence of *S. aureus*. Nevertheless, several recent studies reported that co-culture with *S. aureus* can influence *P. aeruginosa* phenotypic evolution, including motility, antibiotic sensitivity, and pyocyanin production [65, 67, 74], and we previously showed that coexisting isolates engage in more efficient trophic cooperation through acetoin metabolism [27]. Whether such interspecies interactions exert sufficient selective pressure to influence the trajectory of *P. aeruginosa* pathoadaptation *in vivo* remains an open question that will require longitudinal studies in co-infected versus mono-infected patients.

## Acknowledgments

This work was supported by the Fondation pour la Recherche Médicale, grant number ECO20170637499 to LC; the associations “Vaincre la mucoviscidose” and “Gregory Lemarchal” to KM.

## Ethical statement

All the strains used in this study were collected as part of the periodic monitoring of patients at the Hospices Civils de Lyon. This study was submitted to the Ethics Committee of the Hospices Civils de Lyon (HCL) and registered under CNIL No 17-216. All the patients were informed of the study; however, as the study was non-interventional no written informed consent was required under local regulations.

