## Supplementary data for "Diverse pathoadaptive trajectories enable *Pseudomonas aeruginosa* to coexist with *Staphylococcus aureus*"

#### Supplementary materials and methods

##### Bacterial whole genome sequencing

The genomic DNA of the 24 *P. aeruginosa* clinical CF strains and the 20 strains evolved from the ancestral PA190A strain were sequenced using Illumina Miseq, Nextseq 500, or Novaseq 6000 (Table S3). For Miseq sequencing, libraries were generated using the Nextera XT DNA Library Preparation Kit (Illumina, San Diego, CA, USA). WGS was then performed to generate 250 bp paired-end or 300 bp paired-end reads. For NextSeq 500 and Novaseq 6000 sequencing, the library was constructed by using the TruSeq DNA PCR-Free Library Preparation Kit (Illumina, Inc., San Diego, CA, USA) and WGS produced paired-end reads of 150 bp. The strains PA190A and PA235A were also sequenced using Nanopore technology. Genomic DNA was extracted using the DNA Isolation Kit (MO BIO) and WGS was performed using a FLO-MIN106 flow cell. All these data are available on the European Nucleotide Archive (ENA) under the BioProject PRJEB86999.

##### Genome assembly, sequence typing and annotation

For each of the 44 data sets generated by Illumina technology, reads were demultiplexed. Adapter sequences and other Illumina-specific artifacts were removed using Fastp v0.23.4 software [1], which also performed read trimming with the default cut window size and mean quality, pruning polyG and polyX tails, and correcting bases in overlapped regions. Reads shorter than 50 bp were discarded. Assemblies were conducted using SPAdes v3.15.5 [2] with the careful mode enabled, the read coverage cutoff value and the k-mer sizes set to auto. PA190A and PA235A genomes were circularized with a specific assembly step from both Illumina and Nanopore reads using Unicycler v0.5.0 [3]. Contigs shorter than 300 bp were removed through Seqkit v2.6.1 [4]. Assembly quality control was performed using Quast v5.2.0 [5]. A final global report was generated by MultiQC v1.8 [6]. Sequence types (Table S3) were determined using MLST v2.23.0 (available at: https://github.com/tseemann/mlst) [7]. Genomes were annotated through Bakta v1.9.1 [8], using PAO1 GenBank file (NCBI Reference Sequence: NC_002516.2) as the primary protein database, supplemented with Bakta database version 5.0 (December 2023). A specific database containing 200 genomic non-coding RNA sequences from PA14 was mapped to each genome using blast v2.15.0 [9].

FASTA, GFF and GenBank files as well as KEGG metadata of the *P. aeruginosa* PAO1 and PA14 reference genomes were downloaded (NCBI RefSeq assemblies: GCF_000006765.1 and GCF_000014625.1). In order to cross-reference gene identifiers between all strains, all FAA files were merged into a single file and CD-HIT v4.8.1 [10] was then used to form sequence clusters. Each sequence was grouped with the most similar cluster (i.e., accurate mode) based on global sequence identity, using a threshold of 95% and a length of at least 60% of the representative sequence of the cluster.

##### Global phylogenetic analysis, gene analysis and genome-wide association study

Three comprehensive analyses focusing on single nucleotide polymorphisms (SNPs), gene content, and k-mers were conducted on 23 *P. aeruginosa* clinical strains isolated, as previously described [11]. Briefly, for gene-based analyses, a presence/absence matrix was derived from clustering results obtained via CD-HIT. In the first step, the Boruta R package [12] was employed for feature selection, aiming to identify all relevant variables potentially predictive of interaction type. In the second step, Cohen’s Kappa coefficients were computed from models trained using Least Absolute Shrinkage and Selection Operator (LASSO) regressions to evaluate the discriminative power of gene content. The dataset was split into a training set (75%) and a test set (25%). An initial Cohen’s Kappa value was computed by comparing predicted versus observed phenotypes and was subsequently benchmarked against a distribution of 500 Kappa values obtained by randomly re-assigning phenotypic labels. This entire procedure was repeated 1000 times to generate resampled training and testing sets. Details on the R packages used for SNP and gene analyses are provided in the Statistics section and accessible (https://sourceforge.net/projects/paevol/files/). A final analysis focusing on k-mers was performed using DBGWAS v0.5.4 [13], comparing the frequency of k-mers in coexisting versus competitive strains, while accounting for the population structure.

#### Construction of the *P. aeruginosa* Tn-Seq library

To construct the mutant library, the transposon and its transposase were transferred to *P. aeruginosa* by bacterial conjugation with the donor strain *E. coli* MFDpir which carries the plasmid pSAM_DGm [14] (Table S2). The transposon then inserts uniquely and randomly at TA sites within the *P. aeruginosa* genome, generating a population in which each individual carries only a single insertion. To achieve this, equivalent volumes of cultures adjusted to 2.5 $OD_{600nm}$ from the donor strain MFDpir/pSAM_D_Gm and the recipient *P. aeruginosa* strain were sampled from overnight pre-cultures in LB broth and mixed in a sterile tube. After homogenization and centrifugation for 10 minutes at 4000g, the supernatant was discarded, and the pellet was suspended in 100 µL of LB supplemented with 0.3 mM diaminopimelic acid. The mixture was then spotted in 18 drops onto pre-dried LB agar plates with increased firmness (15 g/L agar). The plates were dried for 30 minutes and incubated at 37°C for 2 hours. Each drop was then harvested with a loop and suspended in 1 mL of LB medium, diluted to $10^{-2}$, and plated as a lawn onto LB agar. After incubation at 37°C for 30 hours, the mutants were harvested with a rake and transferred into LB. The OD was measured and adjusted to 30 OD/mL with LB medium. Finally, the resulting transposon mutant library was mixed with glycerol to a 1:1 ratio and stored at -80°C until use.

#### Tn-Seq library sequencing

For each sample, 50 µg of DNA was digested with 50 U of MmeI in a final volume of 1.2 ml at 37 °C for 1.5 h. Digestions were purified with a QIAquick PCR Purification Kit (Qiagen). The samples were then concentrated with a vacuum concentrator to obtain final volumes of 20 µl, which were deposited on 1 % (w/v) agarose gels. Each gel was cut out to extract the digested 1.3–1.8 kb fragments containing the transposon and adjacent genomic DNA using a QIAquick Gel Extraction kit (Qiagen). For each sample, 500 ng of digested and purified DNA was ligated to 0.44 µM of double-stranded barcoded adapters with 2000 U of T4 DNA ligase in a final volume of 50 µl at 16 °C overnight. Five 18-cycle PCRs were performed per sample to amplify the genomic DNA adjacent to the transposon. Each reaction mix contained 100 ng of DNA, 1 U of Q5 DNA polymerase (New England Biolabs), 1× Q5 buffer, 0.2 mM of dNTPs, and 0.4 µM of the L1022 and L1023 primers (Table S2). The five reaction products were pooled per sample and concentrated with a vacuum concentrator to obtain 25 µl samples that were deposited on a 1.8 % (w/v) agarose gel. The 125 bp bands were cut out and extracted with a QIAquick Gel Extraction kit (Qiagen). All gel electrophoresis and gel extraction steps were carried out on a blue-light transilluminator to avoid DNA damage, and DNA was stained with GelGreen (Biotium). Finally, DNA samples were dialysed for 4 h on 0.025 µm nitrocellulose membranes (Millipore) deposited on sterile ultra-purified water. Thirty nanograms of each DNA library were sequenced using Illumina NextSeq 550.

#### Supplementary tables

**Table S1:** strains and morphological features

**Table S2:** primers and plasmids

**Table S3:** overview of sequenced strains, STs and genome sizes

**Table S4:** mutations of PA190B in comparison to PA190A

**Table S5:** inhibition halos during experimental evolution

**Table S6:** mutations of PA190 during experimental evolution

**Table S7:** Tn-seq analyses

**Table S8:** genes impacted in vivo

#### Supplementary figures

**Figure S1:** methodological scheme for competition tests

**Figure S2:** methodological scheme for experimental evolution

**Figure S3:** results from global approaches in vivo (PCA, Lambda, LASSO)

**Figure S4:** genome size comparison in coexisting and competitive isolates.

### Figure S1: Competition test used in this study.

**A.** A suspension of *P. aeruginosa* is spotted onto a lawn of *S. aureus* on a TSA plate. After 24 hours of incubation at 37 °C, the presence and size of the resulting inhibition halo are measured to quantify the interaction state, as described in Panel C.

**B.** A suspension of *S. aureus* alone (monoculture) or mixed with *P. aeruginosa* (coculture) is spotted onto a filter placed on a TSA plate. After 24 hours of incubation at 37 °C, the filter is resuspended in PBS, and the suspension is plated on MSA to enumerate *S. aureus* cells. A competition index is calculated by dividing *S. aureus* counts in monoculture by those in coculture, providing a quantitative measure of the interaction state, as detailed in Panel C.

**C.** Thresholds of inhibition halo sizes (top) and competitive indexes (bottom) used to distinguish coexisting and competitive interaction states.

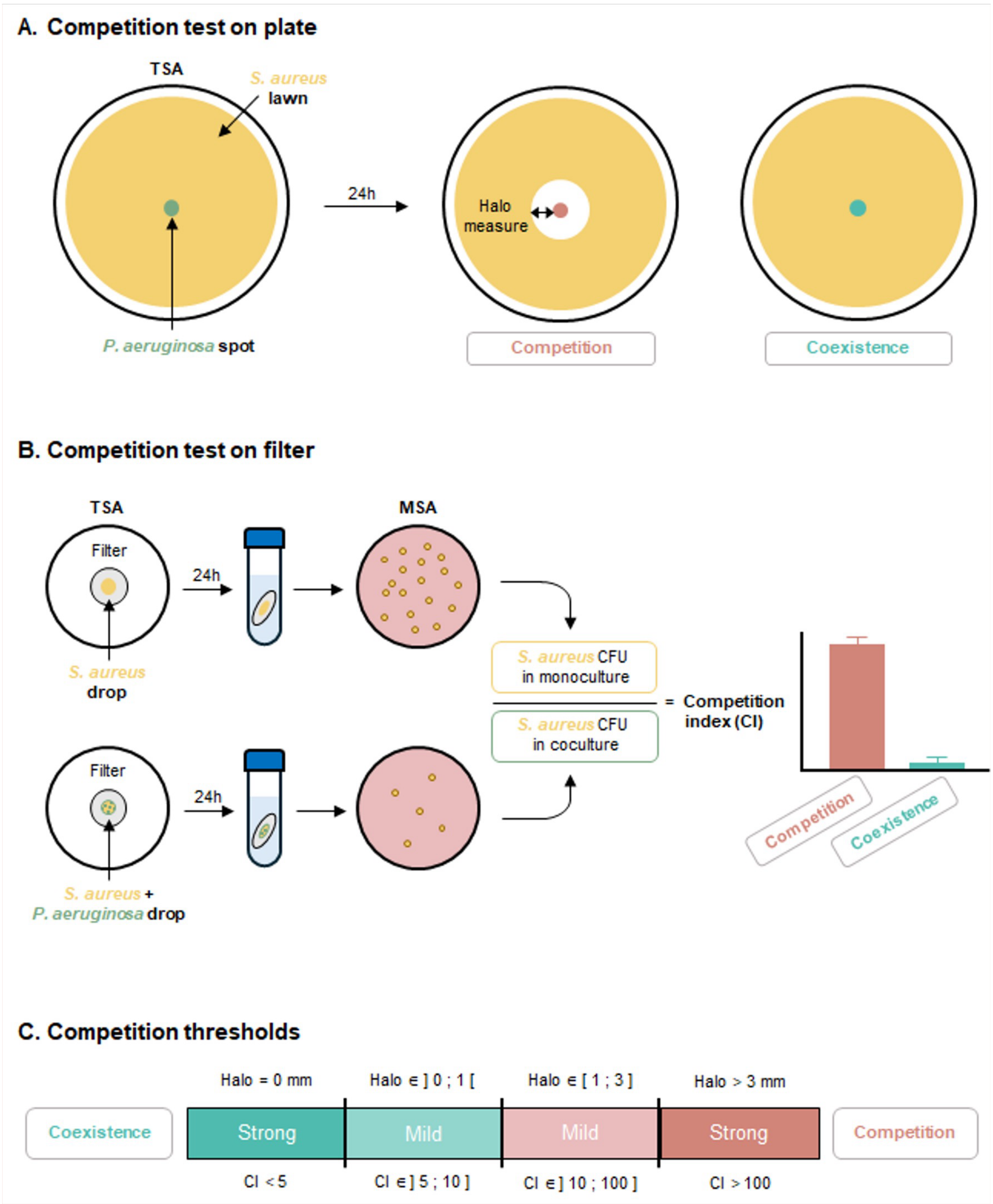

**Figure S2: Schematic representation of the experimental evolution assay of *P. aeruginosa* PA190A and PA190B.**

**A.** *P. aeruginosa* PA190A (competitive, Cp, red) and PA190B (coexisting, Cx, blue) were streaked in monoculture (single vertical streak) or in co-culture (crossed with a horizontal streak of *S. aureus* SA190) on a TSA plate and grown 24h at 37°C.

**B.** Each day for 30 days, *P. aeruginosa* was subcultured onto a fresh TSA plate from two sources: the monoculture streak and the intersection zone of the co-culture cross-streak. The *S. aureus* streak was performed daily using a fresh culture of the ancestral strain.

**C.** Every 5 days during the experimental evolution, the evolving *P. aeruginosa* were isolated on Cetrimide, after which they were precultured in BHI to perform competition tests with the ancestral *S. aureus* SA190 strain.

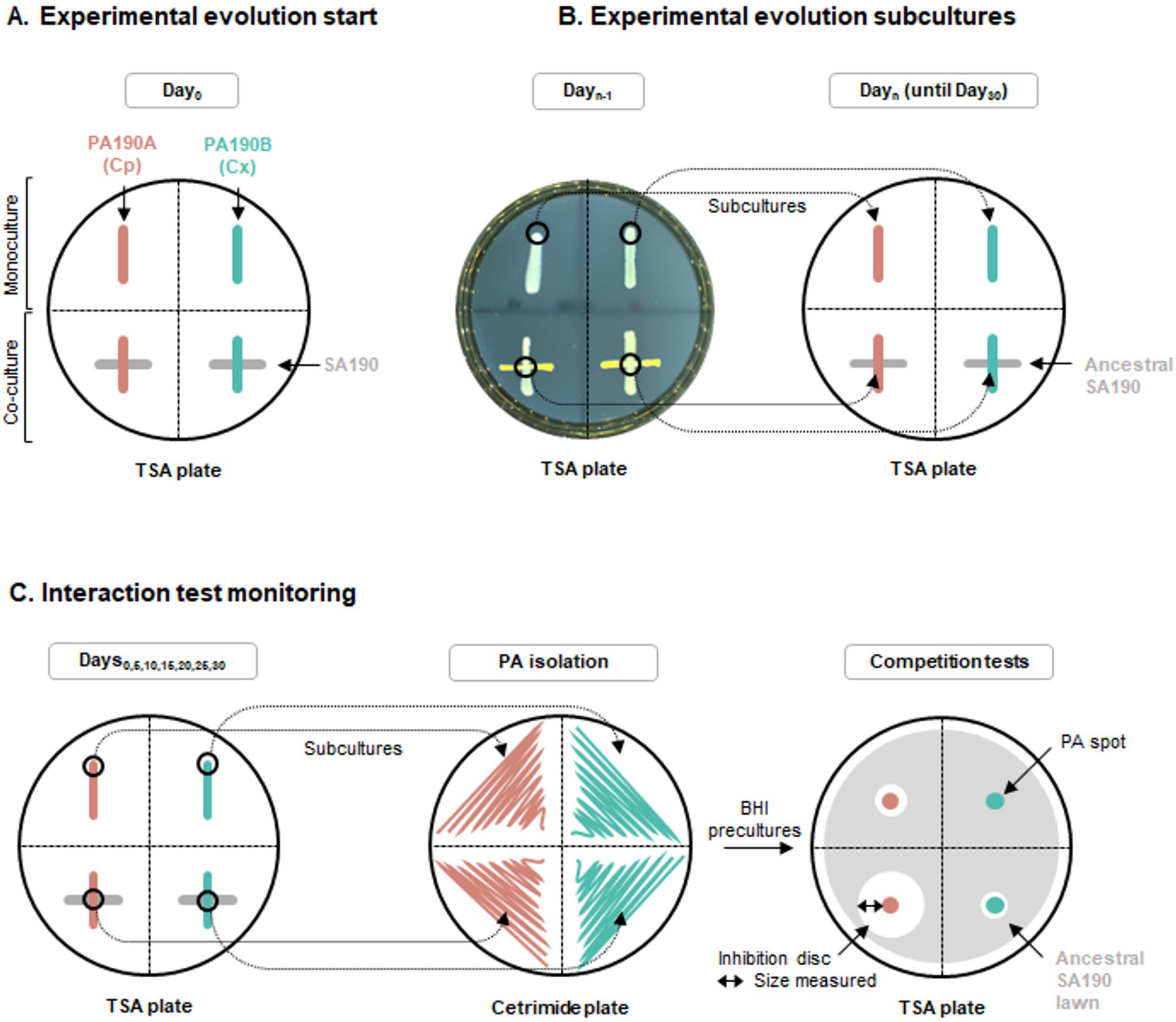

**Figure S3:** Principal component analysis plots on the 23 P. aeruginosa strains focusing on 130 062 SNPs (A-C) or 5 133 genes (D-F) using the two first principal components. Each dot corresponds to one sample and is colored according to (B, E) interaction type, Coexistence (green) or Competition (red). (C, F) their sequence type membership. (G) Investigation of a common heritable trait for coexistence vs competitive by comparing the observed Pagel's lambda measurements based on 130 062 SNPs, with the distribution obtained after 5000 permutations. (H) Investigation of an association between the presence / absence of 5 133 coding sequences with coexistence vs competition by the comparison of Cohen's Kappa coefficient measurements with the distribution obtained by 500 permutations of Kappa values from LASSO regressions.

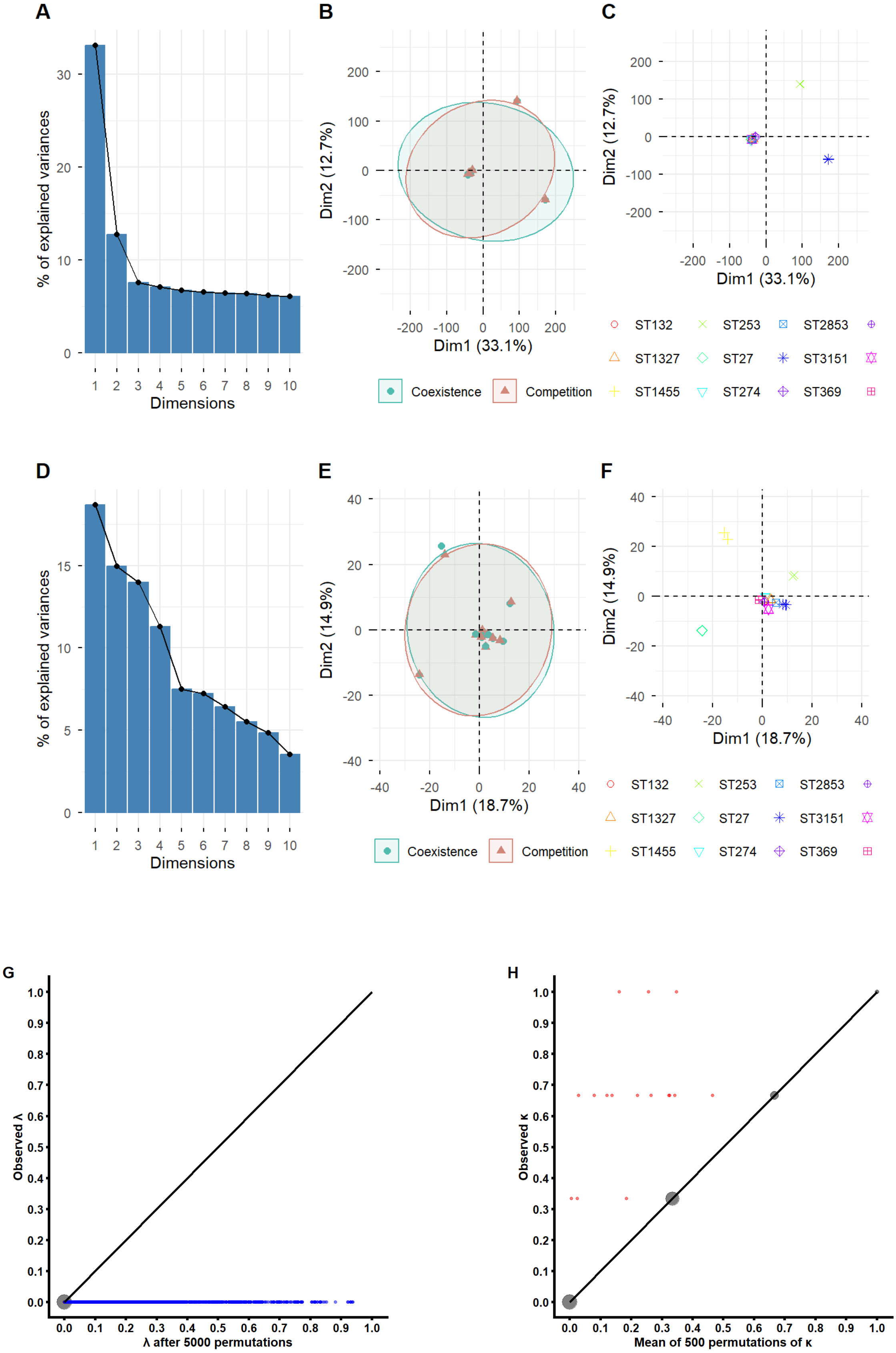

**Figure S4: Genome size comparison in coexisting and competitive isolates.**

**A.** Genome size changes in isolates experimentally evolved from the ancestral strain PA190A. Left panel: individual evolved isolates. Right panel: median genome size ± 95% CI for each interaction state. Circles indicate isolates evolved in monoculture, and triangles indicate isolates evolved in co-culture with *S. aureus*. Genome sizes of the 20 evolved isolates were compared to those of PA190A. Detailed sequencing results are given in Tables S3 and S4. Mann-Whitney test.

**B.** Genome size differences between coexisting and competitive isolates from in vivo pairs. Bars represent the absolute difference in genome size; blue indicates cases where the coexisting isolate has the smaller genome, and red indicates cases where the competitive isolate has the smaller genome. Detailed sequencing results are provided in Table S3.

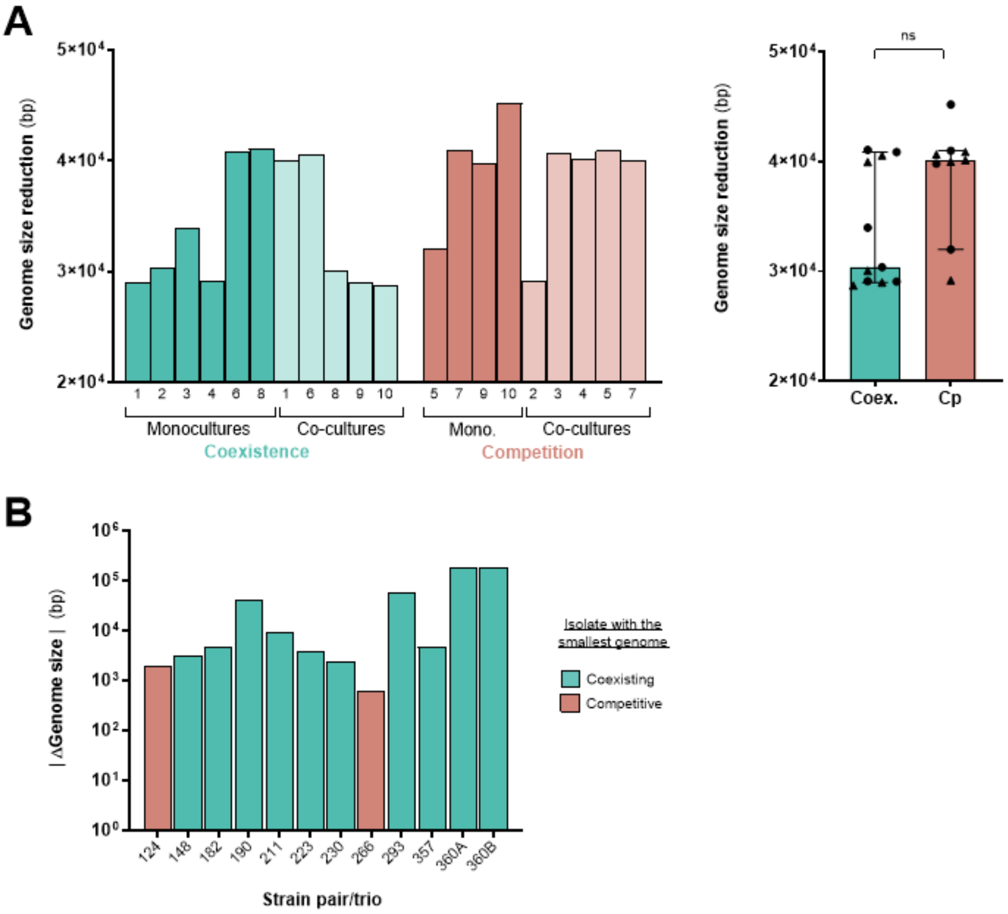
